# Ascorbic Acid Attenuates Virulence and Improves Host Survival during Pseudomonas aeruginosa Infection: In Vitro, In Silico, and In Vivo Evidence

**DOI:** 10.64898/2026.12.22.776276

**Authors:** Victor Manuel Rossano Bringas, Alejandra Ramírez Villalva, Rodolfo García Contreras, Ana Paula Palacios Rodríguez, Geovany Esther Hu Oxte, Maricruz Sanchez Magaña, Fabiola Elizabeth Villa de la Torre, Gabriel Martínez González, Alonso Rubén Tescucano Alonso, Maciel Espinosa Arriaga, Jorge Almeida

## Abstract

The rise of antimicrobial resistance in *Pseudomonas aeruginosa* highlights the critical need for novel therapeutic strategies targeting virulence rather than bacterial viability. This study evaluated the anti-quorum sensing (QS) activity, mechanism, and safety profile of ascorbic acid against six *P. aeruginosa* strains, including multidrug- and extensively drug-resistant clinical isolates. Broth microdilution assays revealed a minimum inhibitory concentration of 1000 µg/mL across all strains. Sub-inhibitory concentrations (250–750 µg/mL) demonstrated a concentration-dependent reduction in key QS-regulated virulence factors, inhibiting pyocyanin by up to 99.72%, elastase by 95.52%, and alginate production by 81.73%. Molecular docking simulations targeting LasR, PqsR, and RhlR transcriptional receptors supported these findings, predicting favorable binding affinities (−5.3 to −5.8 kcal/mol) through key hydrogen-bonding interactions with active site residues, such as Ser129, Gln194, and Ser135. In vitro toxicity assays established high host cell compatibility, maintaining cell viability above 94.95% and hemolysis below 3.99% across therapeutic ranges. Furthermore, in silico ADMET modeling confirmed an advantageous safety and pharmacokinetic profile without drug-drug interaction liabilities. *In vivo* efficacy evaluated in the *Tenebrio molitor* infection model demonstrated that ascorbic acid significantly enhanced host survival up to 70% against highly virulent (Pa14) and resistant (PaBro) strains without exhibiting systemic toxicity at 1000 µg/mL. Overall, these findings demonstrate that ascorbic acid acts as a potent, non-toxic anti-virulence agent capable of attenuating *P. aeruginosa* pathogenicity, supporting its potential as a promising adjunctive therapeutic against recalcitrant infections.

## Introduction

Antimicrobial resistance (AMR), particularly bacterial AMR, has become a crucial global health threat, jeopardising the efficacy of treatment and prevention of infections (1). The misuse of antibiotics in human and animal health, as well as in agriculture, contributes to the spread of resistance genes, creating a “Silent Pandemic” that could surpass other causes of mortality by 2050 (2). Increasing resistance makes some diseases untreatable (3). Especially infections caused by ESKAPE pathogens *Enterococcus faecium*, *Staphylococcus aureus*, *Klebsiella pneumoniae*, *Acinetobacter baumannii*, *Pseudomonas aeruginosa* and *Enterobacter* spp (4). *P. aeruginosa* with carbapenem-resistance is listed among the “critical” group of pathogens by WHO, which urgently need novel antibiotics in the clinics (5).The versatility of this bacterium stems from its genomic variability, metabolic flexibility and phenotypic diversity, enabling it to thrive in diverse environments, both as a harmless saprophyte and an opportunistic human pathogen (6).

*Pseudomonas aeruginosa*, like many bacteria, uses chemical signals to communicate between cells in a process called quorum sensing (QS). QS allows groups of bacteria to sense population density and, in response to changing cell densities, to coordinate behaviors (7). *P. aeruginosa* has an armory of cell-associated (flagella, pili, lectins, alginate/biofilm, and lipopolysaccharide) and extracellular (proteases, hemolysins, cytotoxin, pyocyanin, siderophores, exotoxin A, exoenzyme S, and exoenzyme U) virulence factors. The production of these virulence factors is in turn dependent on quorum sensing (QS)(8). One of the best studied quorum sensing systems is N-(3-oxo-dodecanoyl) homoserine lactone (3oc12) based on the LasI/LasR (9), RhlI/RhlR responsive to the C4-HSL, respectively (10), and the Pqs system responsive to 2-heptyl-3-hydroxy-4(1H)-quinolone or PQS (Pseudomonas quinolone signal) (11).

Inhibiting the production of virulence factors by interfering with QS may be a better approach than killing or inhibiting growth to regulate the pathogenicity and virulence of pathogenic bacteria such as *P. aeruginosa* (12). For example curcumin, which has been shown to be an important inhibitor of virulence through the blocking of quorum sensing in *P. aeruginosa* (13). In this context, vitamin C (ascorbic acid) represents one of these alternatives. It is inexpensive, readily available, and has few or no adverse effects, and numerous studies have demonstrated and evaluated its antibacterial action (14).

Although previous studies have explored the anti-quorum sensing potential of sodium ascorbate or ascorbic acid formulations, those investigations were largely restricted to standard laboratory strains (such as Pa01) or combination regimens, leaving their efficacy against extreme clinical resistance phenotypes and their functional impact in whole-organism infection models uncharacterized. Furthermore, while our group recently demonstrated the anti-virulence potential of the lipophilic dicarboxylic acid azelaic acid using a standardized multi-tiered screening pipeline (19), evaluating ascorbic acid within this comparative framework addresses a critical translational gap. Unlike azelaic acid, whose clinical application is primarily limited to topical dermatological formulations, ascorbic acid (vitamin C) is an FDA-approved, water-soluble essential micronutrient with well-established systemic safety profiles for high-dose oral and intravenous administration in humans, offering immediate potential for systemic or pulmonary adjunctive therapy.

To the best of our knowledge, this study provides the first comprehensive evaluation of free ascorbic acid against clinical pandrug-resistant (PDR) *P. aeruginosa* isolates, alongside the first demonstration of host survival protection and direct in vivo pyocyanin suppression within the *Tenebrio molitor* infection model. By integrating phenotypic virulence assays across reference and clinical MDR/PDR strains, multi-target molecular docking (LasR, RhlR, and PqsR), ADMET profiling, primary mammalian cell biocompatibility, and in vivo survival and tissue pigment quantification, this work establishes the distinct mechanistic and translational value of ascorbic acid as a non-bactericidal anti-virulence candidate.

## Methods

### Strain Preparation and Minimum Inhibitory Concentration

Three reference strains (Pa01, Pa14, ATCC 27853) and three clinical isolates from the University of Ixtlahuaca CUI—PaBro (PDR, bronchial aspirate), PaHem (PDR, blood culture), and PaHer (MDR, wound)—were maintained on 1.5% LB agar (37 °C, 20 h). Ascorbic acid MICs (31.25–1000 µg/mL in DMSO) were determined in triplicate by broth microdilution in MHB 10^5^ CFU/mL final inoculum, 35±2 C, 20 h) alongside sterility, growth, and DMSO vehicle controls, following CLSI standards (15,16)

### Preparation of strains and addition of evaluated molecules

Standardized overnight LB broth cultures (OD_600_) of the six P. aeruginosa strains were inoculated into 25 mL of fresh LB broth and exposed to filter-sterilized (0.22 µm) sub-inhibitory doses of ascorbic acid (250, 500, and 750 µg/mL in DMSO) alongside untreated and DMSO controls, following our previously reported procedure (13, 19). After 24 h of incubation at 37 °C with shaking (pH maintained at 7.0), final cell densities (OD_600_) were measured prior to virulence factor quantification.

### Determination of Pyocyanin

Pyocyanin levels in cell-free supernatants from ascorbic acid-treated (250–750 µg/mL) and control cultures were quantified via chloroform/0.1 N HCl extraction and spectrophotometric measurement at 520 nm, as previously described by our group (13).

### Determination of alginate

Exopolysaccharide alginate production in cultures exposed to sub-inhibitory concentrations of ascorbic acid (250–750 µg/mL) and untreated controls was quantified using the carbazole–boric acid colorimetric assay, following our previously established protocol (17). Briefly, cell-free supernatants obtained after thermal treatment (80 °C) and centrifugation were precipitated with cold ethanol, resuspended in sterile saline, and reacted with H_3_BO_3_/H_2_SO_4_ and carbazole prior to measuring absorbance at 530 nm.

### Determination of Elastase

Elastolytic activity was quantified using the Elastin–Congo Red (ECR) colorimetric assay (18). Briefly, cell-free supernatants collected after centrifuging 1 mL aliquots from 24 h ascorbic acid-treated (250–750 µg/mL) and control cultures (13,000 rpm, 1.5 min) were mixed (100 µL) with 900 µL of Tris-HCl buffer (pH 7.5) containing 5 mg of ECR substrate (Sigma-Aldrich). Following enzymatic digestion at 37 °C for 2 h, insoluble substrate was pelleted by centrifugation (13,500 rpm, 5 min), and the absorbance of released Congo Red dye was recorded at 495 nm.

### In vivo evaluation using Tenebrio molitor

The protective efficacy of ascorbic acid against acute *P. aeruginosa* infection was evaluated in the *T. molitor* larval model following our previously established methodology (19). Briefly, larvae were challenged via intrahemocoelic injection (10 µL) with standardized suspensions (5x10^5^CFU/mL in PBS) of either the hypervirulent reference strain Pa14 or the pandrug-resistant clinical isolate PaBro. Experimental cohorts included untreated infected controls, uninfected PBS-injected controls, infected larvae treated with ascorbic acid (250–1000 µg/mL), and an uninfected toxicity control receiving ascorbic acid alone at 1000 µg/mL. Larvae were maintained at 30 °C and monitored every 12 h over a 72 h period. Survival distributions were analyzed via Kaplan–Meier curves and compared using the Mantel–Cox log-rank test (p < 0.05) (19).

### *In vivo* quantification of pyocyanin

Pyocyanin levels in *T. molitor* larvae infected with Pa14 or PaBro and treated with ascorbic acid (750 µg/mL) were quantified following our previously validated tissue-extraction protocol (19). Briefly, whole larvae were mechanically homogenized and centrifuged (13,000 rpm, 20 min) to obtain a clarified hemolymph–tissue supernatant, from which pyocyanin was isolated via chloroform/0.1 N HCl liquid–liquid extraction and measured at 520 nm as described for the in vitro assays (13, 19).

### In Vitro Biocompatibility: Murine Macrophage Cytotoxicity and Hemolysis Hemolysis

Membrane-damaging potential was assessed using murine erythrocytes isolated from heparinized whole blood collected following euthanasia under the approved institutional animal welfare protocol (20). After plasma removal by centrifugation (400x g, 5 min), erythrocytes were washed three times in sterile PBS (pH 7.4) and adjusted to a 2% (v/v) suspension. Equal volumes (100 µl) of the erythrocyte suspension and serial dilutions of ascorbic acid in PBS (1, 10, 100, 200, 300, 500, 750, and 1000 µg/ml final concentrations) were combined in 96-well microplates and incubated at room temperature for 3 h with gentle agitation every 60 min. PBS and 1% sodium dodecyl sulfate (SDS) served as negative (0% hemolysis) and positive (100% hemolysis) controls, respectively. Following centrifugation (400 x g, 5 min, 4 °C), 100 µl of cell-free supernatant was transferred to a fresh plate, and hemoglobin release was measured spectrophotometrically at 430 nm. Percentage hemolysis was determined as follows (20):

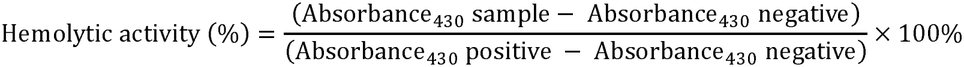

**Equation 1**. Determination of the percentage of hemolysis.

### MTT viability assay on mouse macrophagues

Cytotoxic effects on primary murine peritoneal macrophages (n = 8 mice, each treated as an independent experimental unit) were evaluated via the MTT colorimetric assay in accordance with our approved animal welfare protocol (21). Peritoneal exudate cells were harvested aseptically via cold PBS lavage following euthanasia, centrifuged, and resuspended in FBS-supplemented DMEM. Viable cell counts were determined by trypan blue exclusion before seeding 5x10^4^ cells/well (100 µl) into 96-well plates. After a 24 h adherence period (37 °C, 5% CO_2_) and PBS washing to remove non-adherent cells, macrophages were incubated for 24 h with ascorbic acid in DMEM (1, 10, 100, 200, 300, 500, 750, and 1000 µg/ml). Untreated cells in DMEM and cells exposed to 100 µl DMSO served as negative (100% viability) and positive cytotoxicity controls, respectively. Subsequently, plates were centrifuged (400x g, 5 min), supernatants were aspirated, and cells were incubated with MTT solution (5 mg/mL) for 4 h at 37 °C in the dark. Formazan crystals were solubilized with DMSO for 10 min at room temperature, and optical density was recorded at 570 nm across three independent biological replicates. Percentage cell viability and its complementary cytotoxicity value (100 - % viability) were calculated using Equation 2 (21):

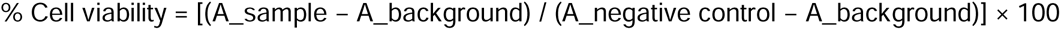

**Equation 2**. Determination of the percentage of cell viability.

When cytotoxicity was expressed, it was calculated as the complement of cell viability:

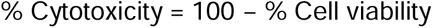

Note that DMSO served two distinct purposes in this assay: as a cytotoxic positive control during cell exposure and, separately, as a solvent to dissolve formazan crystals post-incubation.

### Ligand preparation

Ascorbic acid was selected as the ligand and obtained from the PubChem database in SDF format. Ligand preparation was performed using Avogadro2 and the OpenBabel graphical user interface (GUI), involving the deprotonation of the ascorbic acid. Subsequently, the molecular geometry was optimized using the MMFF94 force field in Avogadro2 to obtain a stable conformation. Finally, the optimized structure was converted to mol2 format, and Gasteiger charges were assigned using AutoDock Tools v.1.5.6 as a preliminary step for molecular docking calculations.

### Protein receptor preparation

X-ray crystallographic structures of key Pseudomonas aeruginosa quorum sensing proteins LasR (PDB ID: 3IX3, chain A), PqsR (PDB ID: 4JVI), and RhlR (PDB ID: 8DQ0) were retrieved from the Protein Data Bank (PDB). Protein preparation was performed using UCSF ChimeraX, which involved removing water molecules, ions, non-standard heteroatoms, and co-crystallized ligands. For docking protocol validation (redocking), native co-crystallized ligands were extracted from their respective binding sites: N-(3-oxododecanoyl)-L-homoserine lactone (OHN) for LasR, 3-amino-7-chloro-2-nonylquinazolin-4(3H)-one (QZN) for PqsR, and 4-(3-bromophenoxy)-N-[(3S)-2-oxothiolan-3-yl]butanamide (K5G) for RhlR. Polar hydrogen atoms were added, and Kollman partial charges were assigned to the receptors using AutoDockTools v.1.5.6. All prepared receptor and ligand structures were subsequently converted into PDBQT format for grid box construction and docking simulations.

### Molecular docking and interaction analysis

Molecular docking calculations were performed using AutoDock Vina v.1.1.2 with an exhaustiveness level of 32 to thoroughly sample the conformational space. Protocol validation was carried out by redocking the native ligand into its original binding site. Docking accuracy was evaluated using the root-mean-square deviation (RMSD), with protocols considered valid when the RMSD value was ≤ 2 Å. Following validation, ascorbic acid was docked into each receptor using grid boxes centered on the binding sites of the crystallographic ligands. The centers and dimensions (15 x 15 x 15 Å) of the grid boxes were as follows: 3IX3 (x: 10.54; y: 4.32; z: 20.98), 4JVI (x: -34.71; y: 56.02; z: 9.17), and 8QD0 (x: 116.01; y: 96.69; z: 137.48)(13). The top-ranked ligand conformations were selected based on predicted binding affinity (kcal/mol) and visual inspection of key interactions within the active site. Protein-ligand interactions—including hydrophobic contacts, hydrogen bonds, and π-interactions—were further characterized using Discovery Studio Visualizer and Protein-Ligand Interaction Profiler (PLIP) (22). This workflow ensured consistent and reproducible docking results across all evaluated receptors.

### Molecular and chemoinformatic properties

Molecular and chemoinformatic properties were obtained using simulation techniques via the online servers Molinspiration, Molsoft, SwissADME, and Osiris Property Explorer. The use of computational software to calculate molecular properties and predict bioactivity allows for the prediction of the site of action, probable route of administration, pharmacokinetic and pharmacodynamic behavior, and potential toxic effects of the molecule of interest. These properties include the partition coefficient, polar surface area, number of rotatable bonds, ADME properties, and Lipinski’s rules. Another relevant aspect is understanding the potential toxicological effects of the compounds; to this end, Osiris Property Explorer compares the molecular properties of the designed compounds with those of known drugs to assess potential tumorigenic or mutagenic risks.

Lipinski’s rules indicate that for a compound to exhibit good bioavailability and be suitable—preferably for oral administration—it must meet the following criteria: a) LogP value <5; b) TPSA <140 Å; c) molecular weight <500 Da; d) hydrogen bond donors (-NH, -OH) <5; e) hydrogen bond acceptors (N, O) <10. When these conditions are met, the molecule under study tends to show good therapeutic potential.

## Results

### Antimicrobial Susceptibility Profiles and Minimum Inhibitory Concentration of Ascorbic Acid

Clinical isolates were classified as MDR, XDR, or PDR using Magiorakos et al. (43) criteria and CLSI M100 (35th ed., 2025) breakpoints across 12 agents representing eight antimicrobial classes: carbapenems (meropenem, imipenem), cephalosporins (cefepime, ceftazidime), β-lactam/β-lactamase inhibitor combinations (piperacillin–tazobactam, ceftazidime–avibactam), monobactams (aztreonam), fluoroquinolones (levofloxacin, ciprofloxacin), aminoglycosides (tobramycin, amikacin), and polymyxins (colistin) (15,44). Specifically, PaBro and PaHem displayed a pandrug-resistant (PDR) phenotype with resistance to all tested drugs, whereas PaHer exhibited a multidrug-resistant (MDR) profile while remaining susceptible to colistin, aztreonam, carbapenems, and ceftazidime–avibactam.

The MIC values evaluated for ascorbic acid ranging from 125 to 750 μg/mL showed no inhibitory activity. Growth inhibition was evident only at 1000 μg/mL for all strains studied (Table 1).

**Table 1.** Minimum Inhibitory Concentration (MIC) of ascrobic acid against various strains of *Pseudomonas aeruginosa*.

| **Strain** | **MIC (µg/mL)** | **MIC (mM)** | **Growth in DMSO control** |
|---|---|---|---|
| ***P. aeruginosa* Pa01** | 1000 µg/mL | 5.68 | No inhibition |
| ***P. aeruginosa* Pa14** | 1000 µg/mL | 5.68 | No inhibition |
| ***P. aeruginosa* ATCC 27853** | 1000 µg/mL | 5.68 | No inhibition |
| ***P. aeruginosa* Bro** | 1000 µg/mL | 5.68 | No inhibition |
| ***P. aeruginosa* Her** | 1000 µg/mL | 5.68 | No inhibition |
| ***P. aeruginosa* Hem** | 1000 µg/mL | 5.68 | No inhibition |

### Inhibition of Virulence Factors by ascorbic acid

The results confirmed that ascorbic acid reduces the production of each virulence factor evaluated in a concentration-dependent manner. Given that the controls (both the baseline and the DMSO vehicle) showed no inhibitory activity, the effect is entirely attributable to the ascorbic acid treatment (Table 2).

**Table 2.**
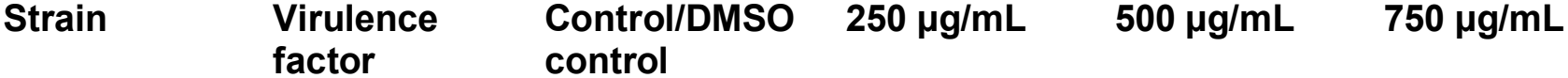
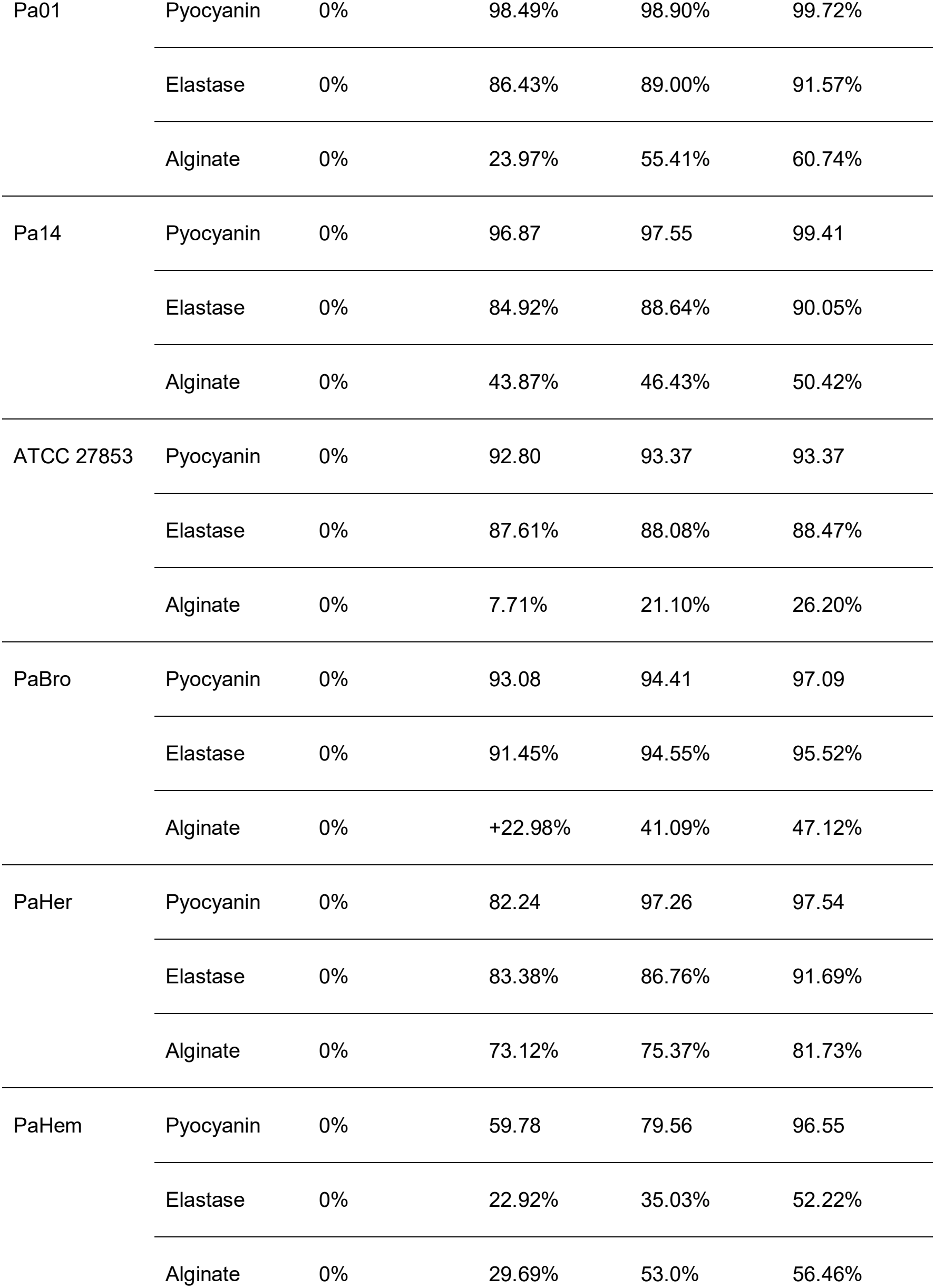
Percentage of inhibition of virulence factors of *P. aeruginosa* under treatment with ascorbic acid.

### Pyocyanin production

Figure 1A shows how ascorbic acid significantly reduced pyocyanin secretion. The most notable effects were observed in strains Pa01, Pa14, PaBro (PDR), and PaHer, reaching inhibition levels of 99% and 97%, respectively, at a concentration of 750 µg/mL. In contrast, the clinical isolate PaHeM (PDR) and ATCC 27853 showed a response with maximum inhibition of 96% and 93%, respectively, at the same concentration. Significant differences in pyocyanin production were observed among ascorbic acid concentrations and controls for all *Pseudomonas aeruginosa* strains tested (one-way ANOVA: Pa01, F(4,15) = 15579.060, p < 0.001; Pa14, F(4,15) = 3540.577, p < 0.001; ATCC 27853, F(4,15) = 2822.048, p < 0.001; PaBro, F(4,15) = 141.198, p < 0.001; PaHer, F(4,15) = 800.580, p < 0.001; PaHem, F(4,15) = 71.003, p < 0.001). Tukey’s HSD post hoc test was subsequently used for pairwise comparisons.

**Figure 1.**
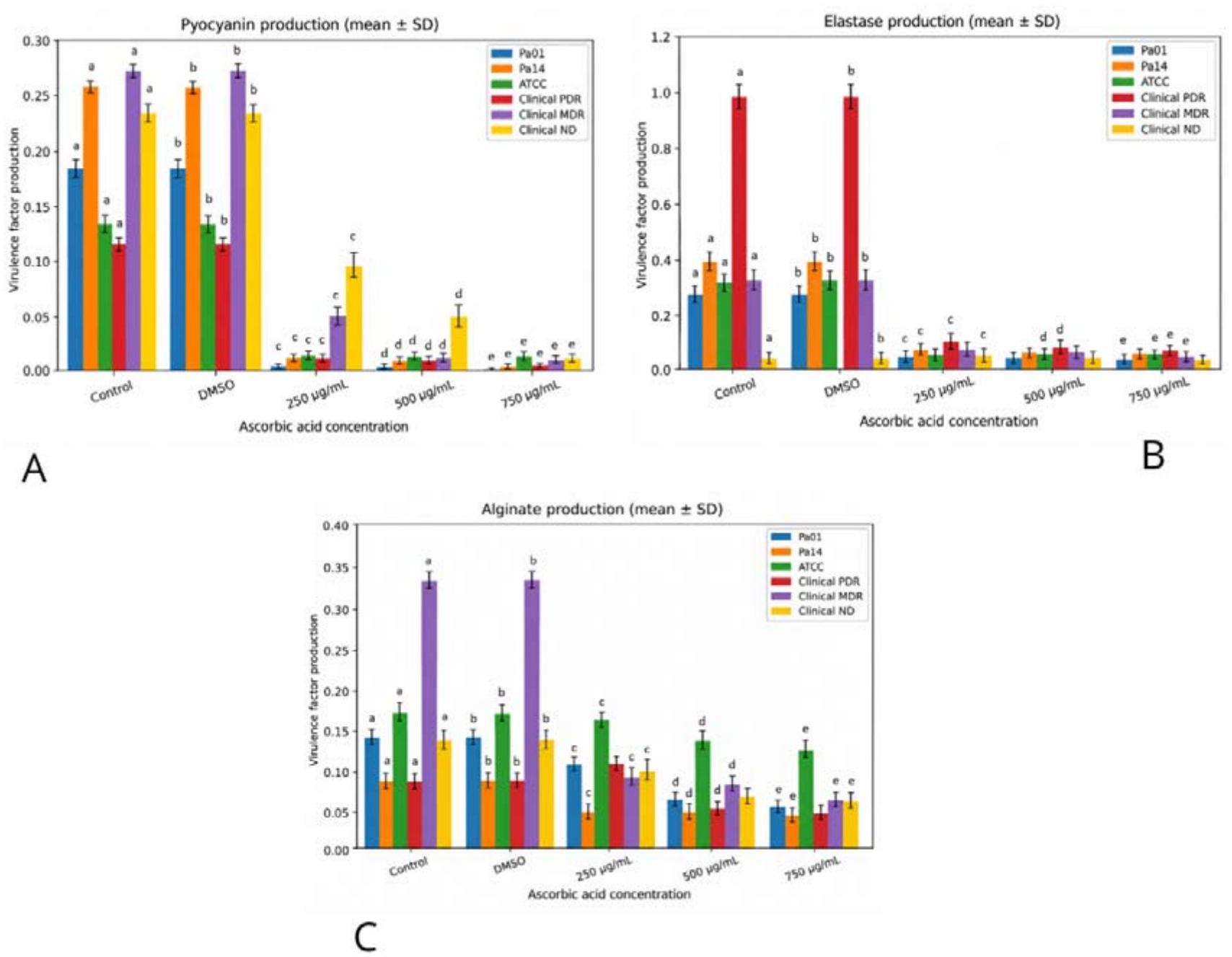
Inhibition of virulence factor synthesis in Pseudomonas aeruginosa strains by ascorbic acid. The expression of main virulence factors including pyocyanin, alginate and elastase was measured across six *P. aeruginosa* strains (reference strains Pa01, Pa14, and ATCC 27853, alongside clinical isolates PaBro [PDR], PaHem [PDR] and PaHer [MDR]). Assessments were conducted under untreated control conditions, solvent control (DMSO), and exposure to ascorbic acid at concentrations of 250, 500, and 750 µg/mL. All optical density measurements were normalized to the final cell density of the bacterial culture (OD600). Data bars depict the mean ± standard deviation (SD) derived from three biological replicates. Distinct lowercase letters placed above the bars highlight statistically significant differences among treatment groups within each strain, as determined by one-way ANOVA with Tukey’s post-hoc test (p < 0.001).

### Elastase production

Figure 1B shows the inhibition of elastase production. The reference strain PaBro was the most susceptible, showing a 95.52% reduction at the highest concentration (750 µg/mL). Strains Pa01, Pa14, and PaHer exhibited inhibition rates of 91.57%, 90.05%, and 91.67%, respectively, at the same dosage. In contrast, the clinical isolate PaHem showed a reduction of only 52.22%. Significant differences in elastase activity were observed among ascorbic acid concentrations and controls for all *P. aeruginosa* strains tested (one-way ANOVA: Pa01, F(4,15) = 2719.988, p < 0.001; Pa14, F(4,15) = 3818.898, p < 0.001; ATCC 27853, F(4,15) = 15827.432, p < 0.001; PaBro, F(4,15) = 32829.154, p < 0.001; PaHer, F(4,15) = 2532.983, p < 0.001; PaHem, F(4,15) = 27.576, p < 0.001). Tukey’s HSD post hoc test was subsequently used for pairwise comparisons

### Alginate production

The inhibitory effect of ascorbic acid on alginate production is illustrated in Figure 1C. PaHer was the most susceptible, showing an 81.73% reduction, followed by Pa01 with 60.74%; inhibition exceeding 50% was observed for PaHem and Pa14, while the ATCC strain showed only 26.20% inhibition—all at the highest concentration (750 µg/mL). These results suggest varying degrees of basal mucoidy and metabolic resistance among the clinical strains. Significant differences in alginate production were observed among ascorbic acid concentrations and controls for most *P. aeruginosa* strains tested (one-way ANOVA: Pa01, F(4,15) = 12.696, p < 0.001; Pa14, F(4,15) = 29.882, p < 0.001; PaBro, F(4,15) = 10.108, p < 0.001; PaHer, F(4,15) = 86.379, p < 0.001; PaHem, F(4,15) = 22.567, p < 0.001). In contrast, no statistically significant differences were detected for the reference strain ATCC 27853 (F(4,15) = 0.183, p = 0.943). Tukey’s HSD post hoc test was subsequently used for pairwise comparisons.

### Molecular docking

For this study, a molecular docking analysis was performed on three proteins related to the quorum sensing system: LasR (PDB ID: 3IX3), PqsR (PDB ID: 4JVI), and RhlR (PDB ID: 8DQ0). Validation of the grid boxes for each protein was carried out through a redocking analysis with the co-crystallized ligand, in addition to an evaluation of the molecule of interest (ascorbic acid).

For the LasR protein (PDB ID: 3IX3, chain A), redocking of its native ligand OHN yielded a binding affinity of -7.9 kcal/mol and exhibited hydrogen-bonding interactions primarily with Tyr64 and Ser129 according to PLIP analysis, whereas visualization using UCSF Chimera also revealed an interaction with Asp73. The root mean square deviation (RMSD) of the redocking was 1.472 Å, successfully validating the docking protocol (Fig. 2a).

**Figure 2.**
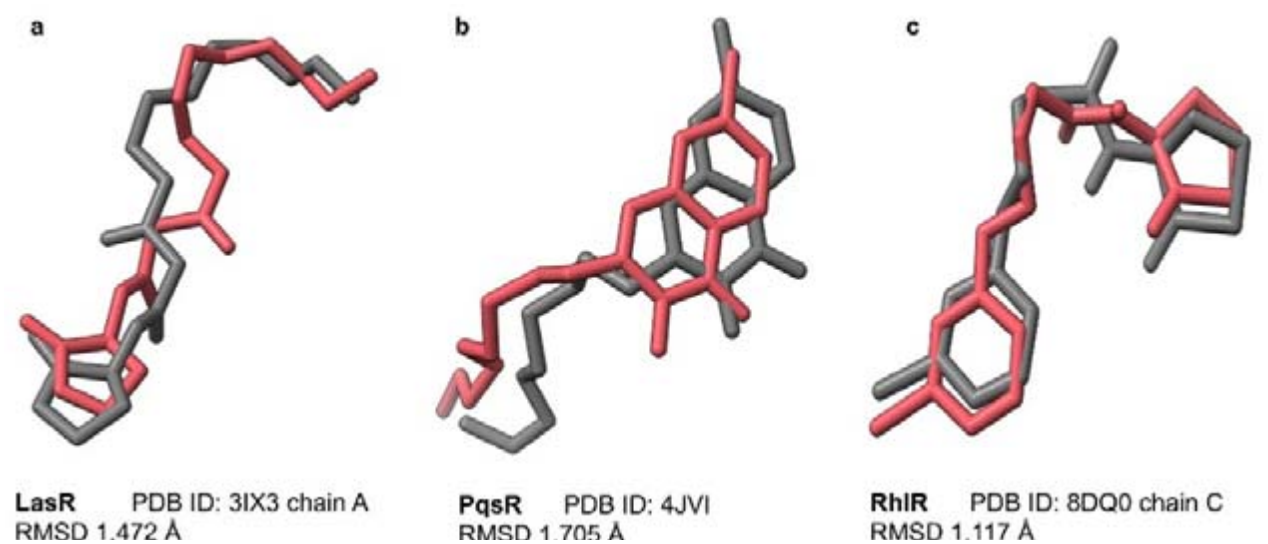
Redocking analysis. Structural alignment demonstrating the reproduction of crystallographic poses. The co-crystallized native ligands (gray) are compared against the redocked poses (pink) for: (a) LasR (PDB ID: 3IX3), (b) PqsR (PDB ID: 4JVI), and (c) RhlR (PDB ID: 8DQ0). In all cases, the protocol successfully reproduces the experimental binding mode with an RMSD below 2Å.

Docking calculations performed with the two ligands demonstrated that ascorbic acid exhibited a predicted binding affinity of −5.8 kcal/mol, maintaining hydrogen-bond interactions principally with Thr75 and Ser129 (Table 3, Fig. 3a).

**Figure 3.**
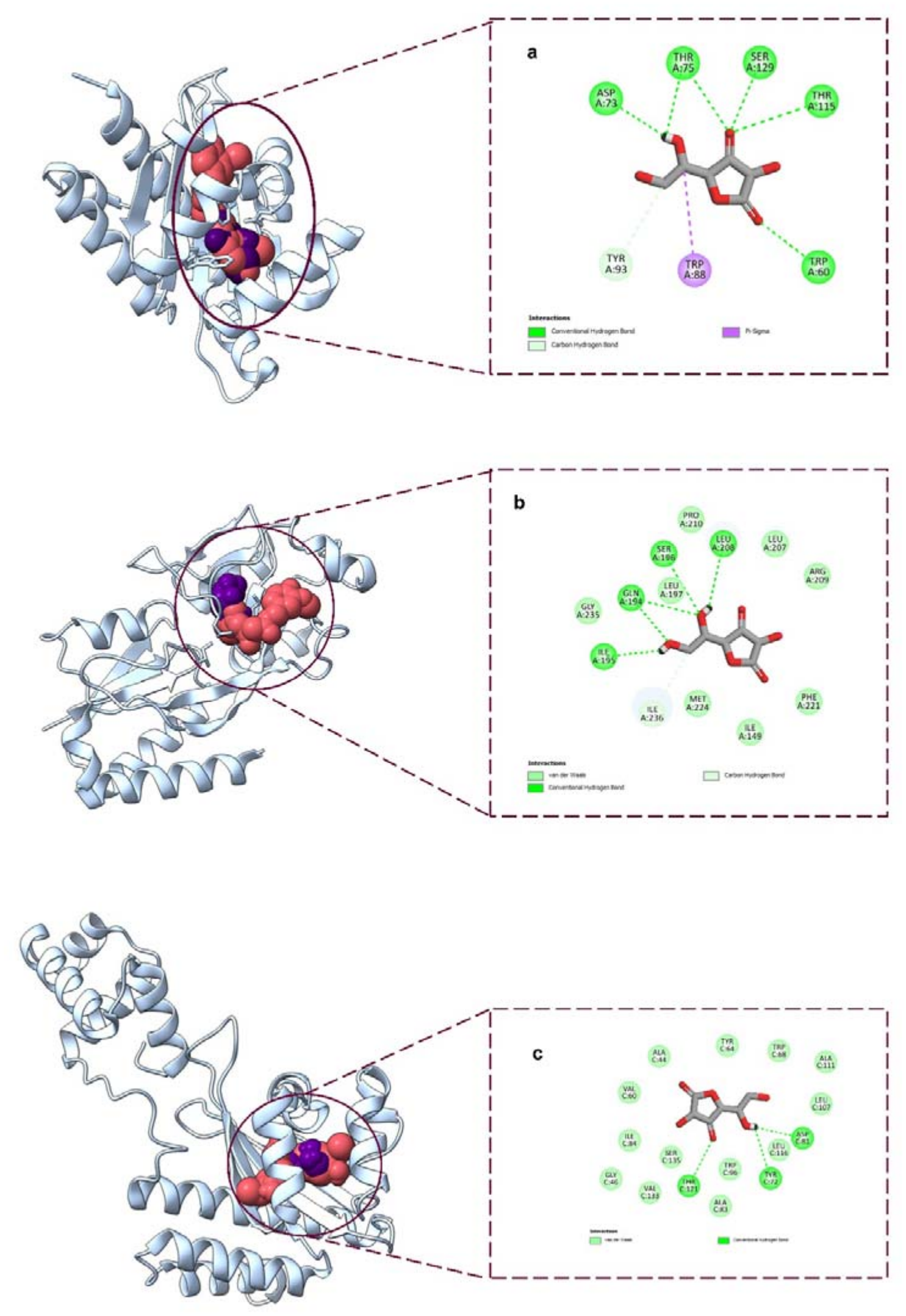
Molecular docking of ascorbic acid (purple sphere) against *P. aeruginosa* quorum sensing targets: LasR (PDB ID: 3IX3), PqsR (PDB ID: 4JVI), and RhlR (PDB ID: 8DQ0). The left panel shows the 3D ribbon structures with superposed ligands in the active site (circled). The right panel shows 2D interaction diagrams for ascorbic acid with (a) LasR, (b) PqsR, and (c) RhlR, respectively.

**Table 3.** Protein–Ligand Interaction Profiler (PLIP) analysis of ascorbic acid binding to selected target proteins.

| PDB ID | Hydrogen bonds |  |  |  |
|  | **Residue** | **Distance H-A (Å)** | **Distance D-A (Å)** | **Donor Angle** |
|---|---|---|---|---|
| **3IX3** | Thr75 | 2.35 | 3.21 | 147.48 |
|  | Thr75 | 1.92 | 2.88 | 168.40 |
|  | Leu110 | 2.67 | 3.09 | 106.66 |
|  | Ser129 | 2.12 | 2.92 | 138.18 |
| **4JVI** | Gln194 | 1.99 | 2.85 | 143.57 |
|  | Ser196 | 2.60 | 3.04 | 107.27 |
|  | Leu197 | 3.01 | 3.94 | 158.38 |
|  | Ile236 | 2.37 | 3.35 | 175.05 |
|  | Ile236 | 3.58 | 3.99 | 108.65 |
| **8DQ0** | Trp 68 | 2.11 |  |  |
|  | Tyr 72 | 2.22 |  |  |
|  | Asp 81 | 2.85 |  |  |
|  | Ser 135 | 2.13 |  |  |

For the PqsR protein (PDB ID: 4JVI), redocking of QZN produced a binding affinity of −7.5 kcal/mol and an RMSD of 1.705 Å (Fig. 2b). The original ligand formed contacts with Ala168, Val170, Leu189, Gln194, Leu197, Leu207, Leu208, Arg209, Ile236, Tyr258, Ile263, and Thr265. Ascorbic acid showed a predicted binding affinity of −5.3 kcal/mol, forming hydrogen bonds with Gln194, Ser196, Leu197, and Ile236 (Fig. 3b and Table 3).

For the RhlR protein (PDB ID: 8DQ0), redocking of K5G produced a binding affinity of -8.8 kcal/mol and an RMSD of 1.117 Å (Fig. 2c). The original ligand formed contacts with chain C: Ala44, Tyr64, Trp68, Leu69, Tyr72, Ile84 and Ser135. Ascorbic acid showed a predicted binding affinity of −5.6 kcal/mol, forming hydrogen bonds with Trp68, Tyr72, Asp81 and Ser135 (Fig. 3c and Table 3).

### Chemoinformatic Properties of Ascorbic Acid

Results regarding chemoinformatic properties and absorption, distribution, metabolism, excretion, and toxicity (ADMET) processes indicate that ascorbic acid possesses a molecular profile that is particularly favorable in terms of safety, solubility, and biological compatibility. Collectively, these characteristics make it a molecule of interest for evaluation as an adjunctive therapeutic agent in infectious diseases, especially given its combination of suitable physicochemical properties, predicted low toxicity, and limited involvement in metabolic processes mediated by cytochrome P450 enzymes.

According to Table 4, ascorbic acid has a molecular weight of 176.12 g/mol, a polar surface area (PSA) of 104.06 Å², and a LogP value of −1.50. Additionally, it features two stereogenic centers and a molar refractivity of 48.92 cm³. The compound violates none of Lipinski’s rules. Its low molecular weight is a favorable pharmacokinetic characteristic, as small molecules generally dissolve, distribute within biological media, and access various body compartments more easily than large molecules. The presence of six acceptors and three donors indicates a high capacity to interact with water molecules and with polar groups found in proteins, enzymes, transporters, and other biomolecules. Furthermore, the relatively high polar surface area favors interaction with aqueous media and explains, at least in part, the high-water solubility characteristic of ascorbic acid.

**Table 4.** ADMET and chemoinformatics properties of ascorbic acid.

|  |  |  |  |  |
|---|---|---|---|---|
|  | Cheminformatics properties |  | Molecular formula | C6 H10 O6 |
|  |  |  | Molecular weight | 176.12 g/mol |
|  |  |  | No. Acceptors | 6 |
|  |  |  | No. Donors | 3 |
|  |  |  | PSA | 104.06 Å<sup>2</sup> |
|  |  |  | LogP | -1.50 |
|  |  |  | Stereo centers | 2 |
|  |  |  | MR | 48.92 cm<sup>3</sup> |
|  |  |  | Lipinski’s rules Violations | 0 violation |
|  |  |  | SMILES | OC[C@@H]([C@H]1OC(=O)C (=O)[C@@H]1O)O |
|  | ADMET processes | Absorption | *WS*<br>*IA (%)*<br>SP<br>SGP<br>P-GP-1-In | Very soluble (-0.505 log mol/L)<br>37.704 %<br>-2.941 (log Kp)<br>No<br>No |
|  |  | Distribution | VDss (human) | 0.044 (log L/kg) |
|  |  |  | BBBP | -0.541 |
|  |  | Metabolism | CYP3A4 substrate | No |
|  |  |  | CYP2D6 substrate | No |
|  |  | Excretion | TC | 0.675 (log ml/min/kg) |
|  |  | Toxicity | AMES toxicity | No |
|  |  |  | Max. tolerated dose (human) | 1.286 (log mg/kg/day) |
|  |  |  | Oral Rat Acute Toxicity (LD50) | 1.192 (mol/kg) |
|  |  |  | Hepatotoxicity | No |
|  |  |  | Skin Sensitisation | No |
|  |  |  | Minnow toxicity | 2.59 (log mM) |
|  |  |  | Reproductive effective | No |
|  |  |  | Tumorigenic | No |
|  |  |  | Mutagenic | No |
|  |  |  | Irritant | No |

PSA= Polar Surface Area; LogP= Partition coefficient; MR= Molar refractivity (cm<sup>3</sup>), SMILES= Simplified Molecular Input Line Entry System; WS: water solubility (log mol/L); IA: intestinal absorption; SP: skin permeability (logKp); SGP: P-glycoprotein substrate; P-GP-1-In: P-glycoprotein I inhibitor; VDss: steady-state volume of distribution; BBBP: blood brain barrier permeability (logBB); TC: total clearance (log mL/min/kg).

A relevant parameter is the LogP value of −1.50. This negative value demonstrates the molecule’s clear preference for hydrophilic environments over lipidic ones. This characteristic is consistent with its behavior as a water-soluble vitamin and has significant implications for its potential therapeutic application, as it shows a lower tendency for lipid bioaccumulation and greater ease in remaining dissolved in biological fluids.

### Absorption and Availability

Within the ADMET profile, one of the most favorable results is the classification of ascorbic acid as “highly soluble,” with an aqueous solubility value of −0.505 log mol/L. The table also predicts an intestinal absorption of 37.704%, a skin permeability of −2.941 log Kp, and an absence of P-glycoprotein inhibitory activity. Before an orally administered compound can be absorbed, it must be dissolved in gastrointestinal fluids; therefore, its high-water solubility reduces the likelihood that dissolution will become a limiting factor for its bioavailability. However, the predicted intestinal absorption of 37.704% suggests that high solubility does not necessarily translate into complete absorption; the actual behavior of ascorbic acid is likely dependent on dose and saturable transport mechanisms.

The absence of P-glycoprotein inhibition is also a favorable characteristic. P-glycoprotein plays an active role in the transport of numerous xenobiotics and drugs and is a potential source of drug-drug interactions. The fact that ascorbic acid does not act as an inhibitor of this transporter reduces the likelihood of significantly altering the disposition of medications that utilize this pathway. This is particularly important if ascorbic acid were to be used as an adjuvant treatment alongside antibiotics, antivirals, antifungals, or antiparasitics.

### Distribution

The steady-state volume of distribution (VDss) is 0.044 log L/kg, and the blood-brain barrier permeability is −0.541. These results are consistent with the molecule’s hydrophilic characteristics, suggesting that ascorbic acid does not undergo extensive distribution into lipid compartments. Blood-brain barrier permeability must also be interpreted within the context of the molecule’s high polarity. A molecule with high PSA and a negative LogP exhibits limited capacity to freely cross lipid membranes via passive diffusion. This characteristic may be advantageous from a safety perspective by reducing non-specific exposure of the central nervous system.

### Metabolism

Ascorbic acid was not identified as a substrate for CYP3A4 or CYP2D6; these two cytochrome P450 isoenzymes are highly significant due to their role in the metabolism of numerous drugs. Consequently, a molecule that does not rely significantly on these pathways might show lower susceptibility to certain types of metabolic interactions, representing a favorable attribute for exploring its combination with other treatments.

### Excretion

The table shows a total clearance of 0.675 log mL/min/kg. This property, combined with high water solubility, is consistent with a molecule that can be efficiently eliminated via aqueous pathways, thereby reducing the likelihood of prolonged accumulation following administration.

### Toxicology

Predictions indicate an absence of toxicity in the AMES test; this is particularly significant as the assay is used to assess the mutagenic potential of compounds. This negative result, along with the classification of the molecule as non-mutagenic and non-tumorigenic, provides a set of favorable indicators regarding genetic safety. Furthermore, the absence of hepatotoxicity and skin sensitization, the negative reproductive effects, tumorigenicity, mutagenicity, and irritation, characterizes a compound with a comparatively low toxicological profile, representing one of the molecule’s key strengths from a chemoinformatics perspective.

The bioavailability radar of ascorbic acid Figure 4A shows a physicochemical profile characterized by low lipophilicity, high polarity, relatively low molecular weight, and limited conformational flexibility. Ascorbic acid has a molecular weight of 176.12 g/mol, a topological polar surface area (TPSA) of 104.06 Å², two rotatable bonds, and a fraction of sp³-hybridized carbon atoms of 0.67. Its lipophilicity is low and a consensus LogP of −1.5. In addition, the compound possesses six hydrogen-bond acceptors and three hydrogen-bond donors, indicating a high capacity for hydrogen bonding.

**Figure 4.**
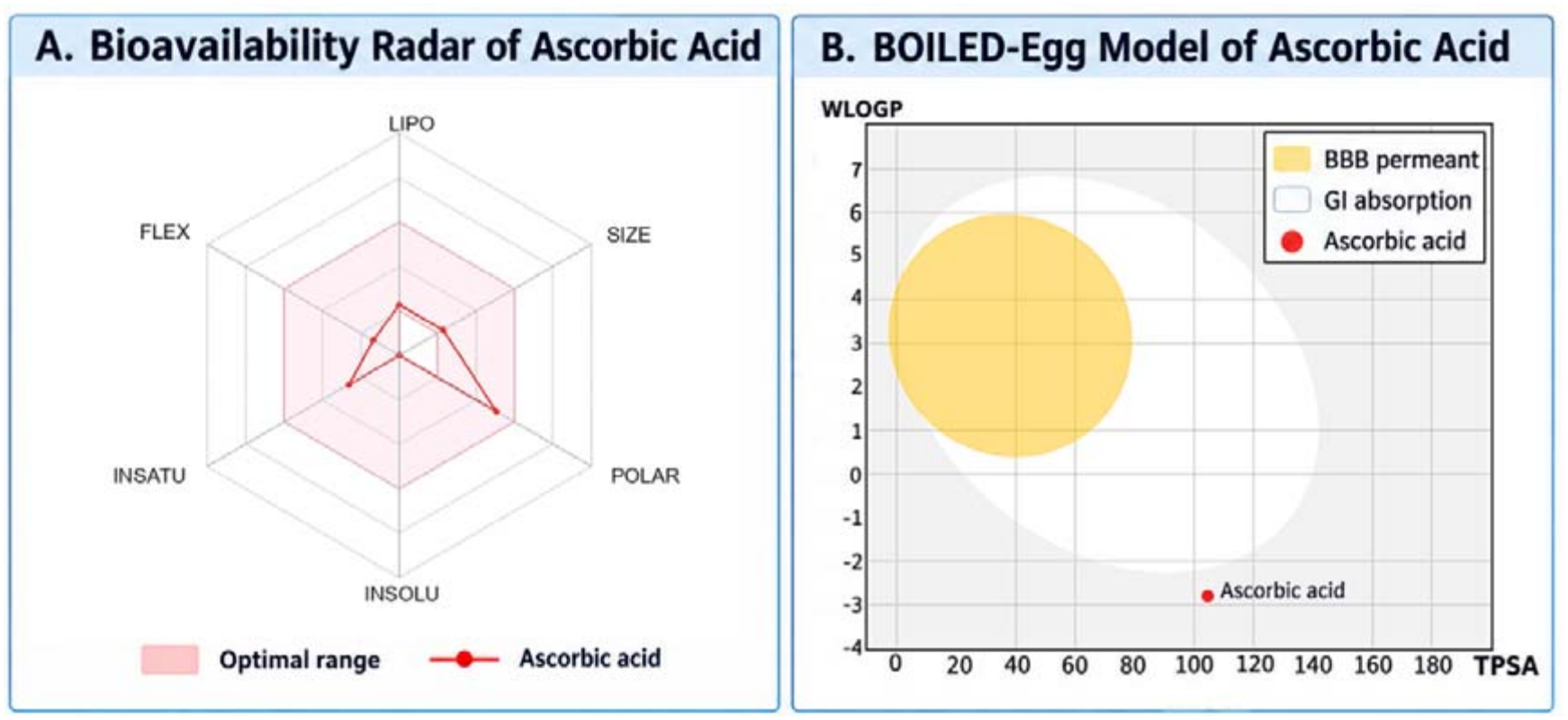
Bioavailability radar and BOILED-Egg model for ascorbic acid. (A) Bioavailability radar showing the physicochemical profile of ascorbic acid according to lipophilicity (WLOGP), molecular size, polarity (TPSA), aqueous solubility (ESOL LogS), saturation (fraction sp³), and molecular flexibility (rotatable bonds). (B) BOILED-Egg model showing the predicted gastrointestinal absorption and blood–brain barrier permeability of ascorbic acid based on its WLOGP (-2.80) and TPSA (104.06 Å²). Obtained from the website https://www.swissadme.ch/index.php

The radar profile is also consistent with the high aqueous solubility predicted by SwissADME. These characteristics suggest that ascorbic acid has favorable aqueous dissolution properties. However, its high polarity and low lipophilicity may reduce passive diffusion through lipid membranes, which is consistent with the predicted low gastrointestinal absorption.

Overall, the bioavailability radar indicates that the physicochemical behavior of ascorbic acid is dominated by its hydrophilic and highly polar nature. Although the compound fulfills the Lipinski criteria without violations and also complies with the Veber and Egan rules, SwissADME assigns a bioavailability score of 0.55. Therefore, the predicted oral bioavailability should not be interpreted solely from its excellent aqueous solubility, since membrane permeability can represent an limiting factor.

The BOILED-Egg Figure 4B analysis is consistent with the physicochemical characteristics identified in the bioavailability radar. Ascorbic acid presents a WLOGP value of −2.80 and a TPSA of 104.06 Å², indicating a highly hydrophilic and strongly polar compound. The SwissADME pharmacokinetic prediction classifies gastrointestinal absorption as low and predicts that the molecule is not able to permeate the blood brain barrier (BBB).

The predicted absence of BBB permeation is compatible with the high TPSA and very low WLOGP, which are unfavorable characteristics for passive diffusion across the highly lipophilic endothelial barrier of the central nervous system. In addition, SwissADME predicts that ascorbic acid is not a P-glycoprotein substrate, suggesting that the low predicted gastrointestinal absorption is not attributed, according to this model, to P-gp-mediated efflux.

Taken together, the BOILED-Egg prediction suggests that ascorbic acid has limited passive membrane permeability despite its high water solubility. Thus, the computational profile indicates a compound with favorable aqueous solubility but comparatively low predicted gastrointestinal absorption and no predicted BBB permeation.

### *In Vitro* and *In Vivo* Biocompatibility and Safety Profile of ascorbic acid

To confirm the biocompatibility and translational safety of ascorbic acid at the concentrations used for anti-virulence activity, *in vitro* assays (Murine Macrophage Cytotoxicity and Hemolysis)) were conducted, alongside an *in vivo* toxicity assay using *Tenebrio molitor*. The *in vitro* evaluation demonstrated a safety profile within the anti-virulence therapeutic range (250 to 1000 µg/mL). The MTT assay on murine macrophage revealed that cell viability consistently remained above 95%, indicating the absence of significant cytotoxicity. Concurrently, hemolytic activity against erythrocytes at these concentrations was strictly below 4% (e.g., 3.99% at 1000 µg/mL). Notably, *in vivo* safety was confirmed via Kaplan-Meier survival curves in the *Tenebrio molitor* model. Larvae injected solely with ascorbic at the highest experimental concentration (1000 µg/mL) exhibited a 100% survival rate throughout the observation period, matching the results of the PBS-treated control group. This absence of systemic *in vivo* lethality demonstrates that, even at the minimum inhibitory concentration (MIC), ascorbic acid is highly biocompatible and well-tolerated by the host organism, reinforcing its potential as a non-toxic anti-virulence therapy (Table 5).

**Table 5.**
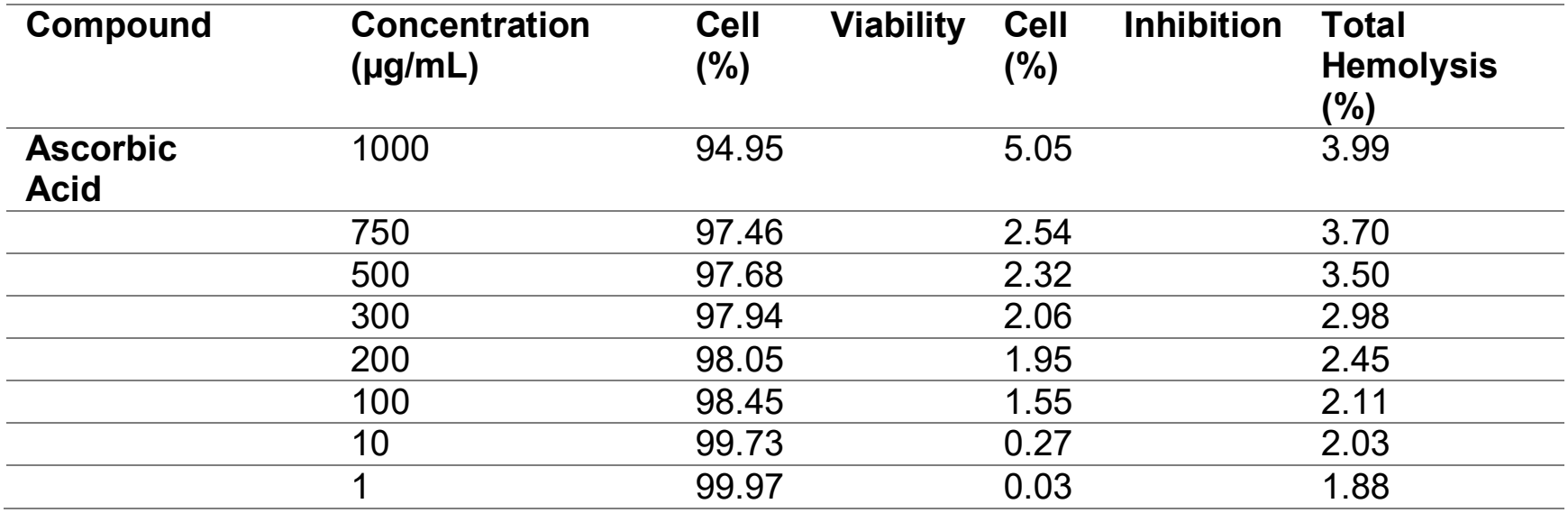
Evaluation of cell viability (MTT assay) and blood compatibility (hemolysis assay) for ascorbic acid. Cytotoxicity and cellular viability were quantified in primary murine peritoneal macrophages following a 24-h incubation period with ascorbic acid using the MTT assay. Hemolytic activity was determined using a 2% (v/v) mouse erythrocyte suspension after 3 h of exposure. Untreated cultures were included as negative controls (representing 100% viability, 0% cytotoxicity, and 0% hemolysis), whereas DMSO and 1% SDS served as positive controls for cell mortality and full hemolysis, respectively. Values correspond to the mean of three independent biological experiments conducted in triplicate.

### *In vivo* Protective Efficacy of ascorbic acid against *P. aeruginosa* Acute Infection

To determine survival resulting from the inhibition of virulence factors, the survival of *Tenebrio molitor* larvae infected with *P. aeruginosa* (Pa14 chosen for being the most virulent strain and the clinical isolate PaBro chosen for its PDR resistance pattern) was monitored for 72 hours and analyzed using Kaplan-Meier survival curves. The validity of the infection model was confirmed by the PBS-treated control group, which maintained 100% survival throughout the experimental period, indicating that the procedure did not affect larval viability. In contrast, untreated infected larvae showed a marked reduction in survival. Infection with the reference strain (Pa14) resulted in a 0% survival rate at 24 hours, while the multidrug-resistant clinical isolate (PaBro) produced a comparable mortality level, with 0% survival, confirming the pathogenicity of both strains in this model. Treatment of both *P. aeruginosa* strains with sub-inhibitory concentrations of ascorbic acid significantly improved larval survival compared to the corresponding untreated groups (Log-rank test, p < 0.0121 and p < 0.0168; Fig. 5). For the PaBro isolate, increasing ascorbic acid concentrations (250, 500, and 750 µg/mL) was associated with a progressive increase in survival, reaching 70% at the highest concentration. A similar protective effect was observed in larvae infected with the Pa14 strain, indicating that the survival benefit was reproducible in both the reference strain and the clinical isolate. To further evaluate the *in vivo* safety of the compound, healthy larvae were injected with ascorbic acid (1000 µg/mL) in the absence of bacterial infection. This group maintained 100% survival throughout the 72-hour observation period comparable to the PBS-treated control indicating that ascorbic acid did not cause detectable systemic toxicity at the highest concentration tested. Overall, these findings demonstrate that molecule significantly improves host survival during *P. aeruginosa* infection without exhibiting detectable toxicity under the experimental conditions, supporting its potential as an anti-virulence therapeutic candidate.

**Figure 5.**
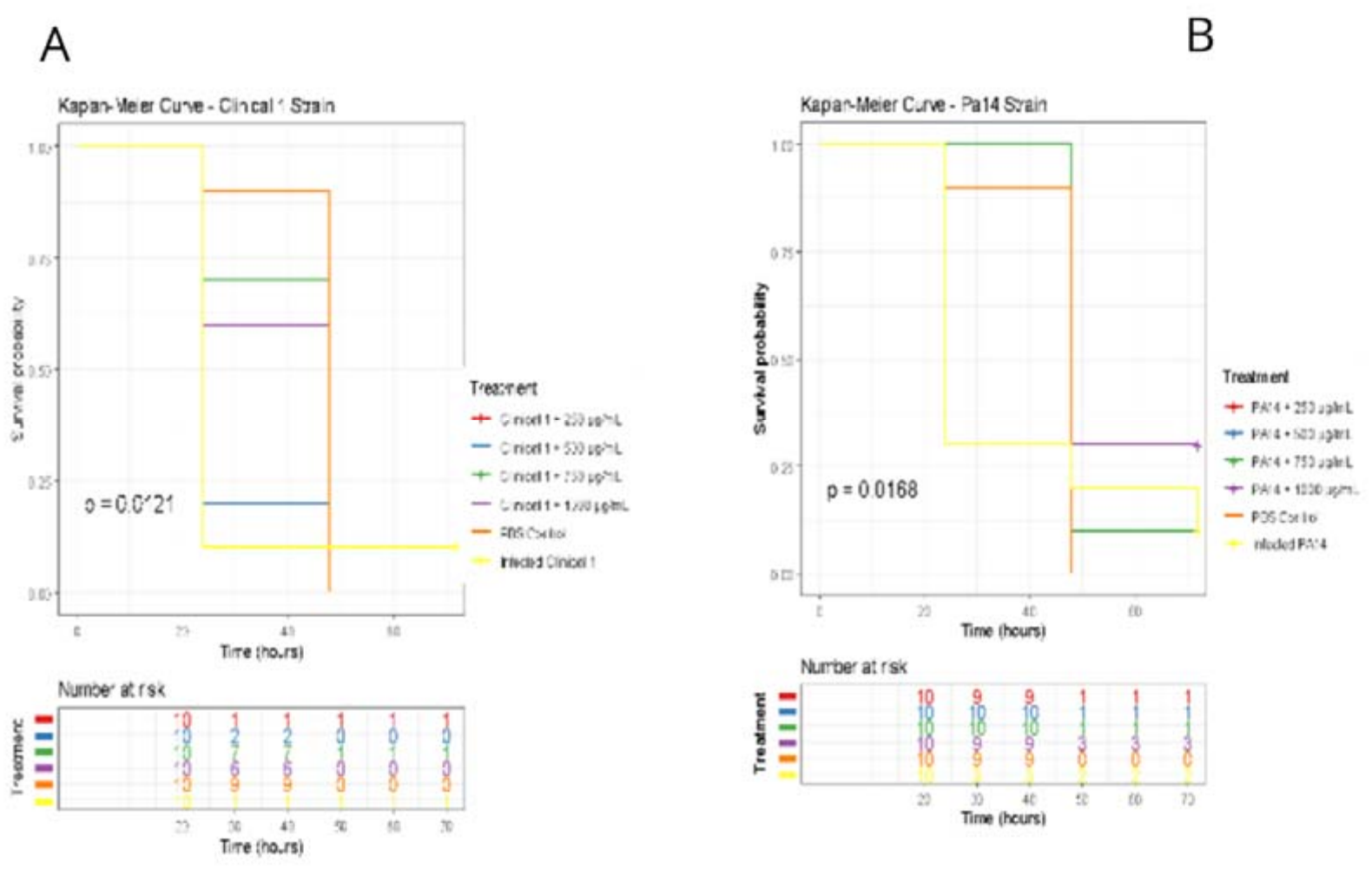
Kaplan-Meier survival curves evaluating the protective effect of ascorbic acid against *Pseudomonas aeruginosa* infection. Survival probability over time (hours) was monitored across different treatment conditions, control groups, and compound concentrations. (A) Survival curve for clinical isolate Clinical 1 (PaBro) (log-rank test: p = 0.0121). (B) Survival curve for reference strain Pa14 (log-rank test: p = 0.0168). Colored lines denote experimental groups: bacterial infection treated with varying concentrations of ascorbic acid (250, 500, 750, and 1000 µg/mL), uninfected PBS vehicle control (orange line), and untreated infection control (yellow line). Corresponding “Number at risk” tables for evaluated time intervals are displayed at the bottom of each panel.

### Effect of ascorbic acid on pyocyanin production *in vivo*

To evaluate if the reduction in virulence identified in vitro was maintained within an in vivo model, pyocyanin expression was measured in *Tenebrio molitor* larvae challenge-infected with *P. aeruginosa* strains Pa14 and PaBro. Mirroring the behavior observed in culture media, ascorbic acid administration decreased pigment levels in the hemolymph and host tissues in a concentration-dependent manner. High amounts of pyocyanin were detected in infected, untreated controls, whereas larvae exposed to sub-inhibitory dose of AA 750 µg/mL showed a sharp decline in pigment yield. Specifically, Pa14 exhibited decreases of 93.75%, while PaBro demonstrated reductions ranging from 92.80% at the lowest tested concentration. This suppression of metabolic virulence factors aligned with enhanced larval survival, as confirmed by Kaplan-Meier analysis. These findings indicate that AA effectively suppresses pyocyanin synthesis in vivo during active infection, while remaining non-toxic to the host at concentrations up to 1000 µg/mL (Figure 6).

**Figure 6.**
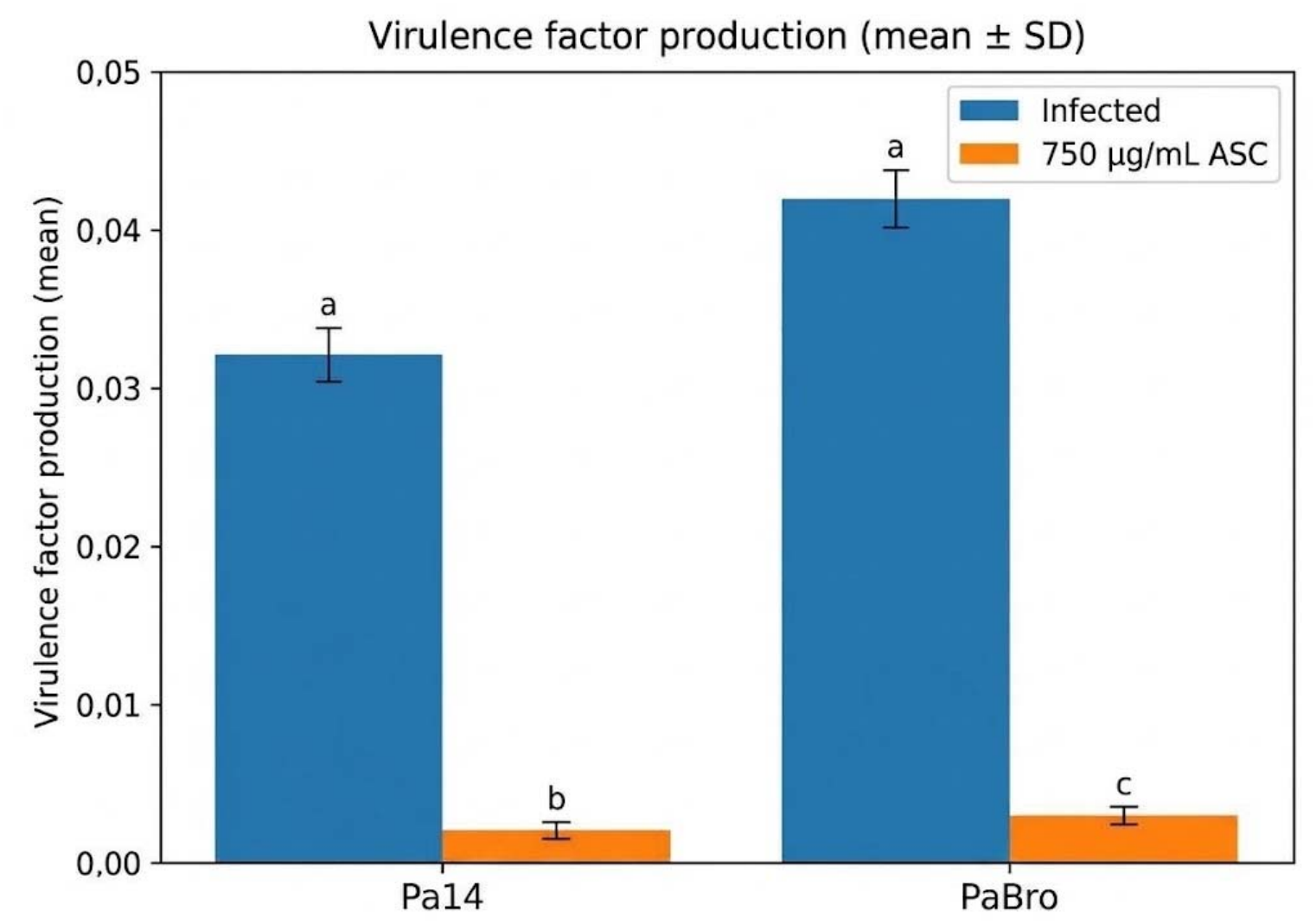
Effect of ascorbic acid on in vivo pyocyanin production in the *Tenebrio molitor* infection model. Larvae were infected with *Pseudomonas aeruginosa* strains Pa14 and PaBro and treated with sub-inhibitory concentration of AA 750 µg/mL. Spectrophotometric quantification of pyocyanin extracted via mechanical lysis and pH-gradient purification. Data represent the mean standard deviation (SD) of three independent experiments.

## Discussion

Due to the indiscriminate use of antibiotics in clinical settings and livestock farming, *P. aeruginosa* has become a notably resistant pathogen, posing a serious threat to public health systems.Therefore, targeting the quorum sensing (QS) machinery that governs virulence in *P. aeruginosa* could be vital for limiting the severity of infections in clinical settings (23). In this context, ascorbic acid in both its acidic form and its conjugate base represents a viable option, as described by El-Mowafy (24).

Theerthankar et al. demonstrated that the amount of pyocyanin is drastically reduced when mixed with ascorbic acid (20 mM) and incubated for 2 to 72 hours. This reduction is less pronounced when the aqueous mixture is buffered to a neutral pH, though it remains dependent on both time and concentration. These results suggest that ascorbic acid reacts with pyocyanin in neutral aqueous media (25) findings that are consistent with observations in strains treated at the concentrations studied. Furthermore,

El-Mowafy et al. reported an inhibition rate for pyocyanin production in *P. aeruginosa* Pa01 ranging from 46% to 55% when treated with sodium ascorbate at 1/8 and 1/20 of the MIC (24).

Farag Mosallam demonstrated that ascorbic acid nanoemulsions (ASC-NE) significantly increased the secretion of the pigment pyocyanin in some isolates, while having no significant effect on others (26). Our own data show levels that are similar and highly competitive with those reported.

Qiaoqiang Li describes how sodium ascorbate acts similarly to an analog of signaling molecules (AHLs), strongly inhibiting the expression of LasR within the as system. This, in turn, reduces associated virulence factors—such as pyocyanin, elastase, and protease—and secondarily inhibits the rhl and pqs systems (27).

A finding of particular clinical relevance is the drastic inhibition of alginate production observed in our treated strains. Alginate, an essential exopolymeric polysaccharide, determines the structural integrity of the biofilm matrix and constitutes the primary diffusion barrier that confers hyper-resistance to aminoglycosides such as tobramycin (28). The blockade of alginate synthesis achieved by ascorbic acid in our model suggests that this compound not only attenuates direct tissue damage mediated by toxins but also has the potential to dismantle the physical protection of the biofilm, thereby sensitizing *P. aeruginosa* to the action of the immune system and conventional antimicrobial agents.

To complement the *in vitro* findings, molecular docking simulations were performed to evaluate the structural basis for the modulation of the LasR receptor by ascorbic acid. The LasR/LasI and RhlR/RhlI quorum sensing (QS) systems regulate the synthesis and transduction of signals mediated by two autoinducers: N-(3-oxododecanoyl)-L-homoserine lactone (3-oxo-C12-HSL) and N-butanoyl-L-homoserine lactone (C4-HSL), respectively. LasI synthesizes 3-oxo-C12-HSL, which activates the cytoplasmic receptor LasR to induce the expression of various virulence factors—including hemolysins, proteases, elastases, and exotoxin A—as well as the mechanisms required for biofilm formation (29). Given that LasR acts as a master transcriptional regulator of *P. aeruginosa* pathogenicity (30,31), its inactivation represents a promising strategy for countering virulence.

Molecular docking calculations revealed that ascorbic acid exhibits a moderate binding affinity (−5.8 kcal/mol), positioning itself near the active cavity and interacting with Thr75 and Ser129. Although its binding energy is weaker than that of the native ligand, its structural alignment within the cavity suggests potential occupancy. It is crucial to note that ascorbic acid interacts with key residues that are highly conserved among LuxR homologs specifically Tyr56, Trp60, Asp73, and Ser129 (32,33) which are essential for ligand recognition and receptor activation. The occupancy of this conserved cavity (Fig. 3a–b) supports a tentative structural model for the observed quorum sensing inhibition, suggesting that ascorbic acid may interfere with autoinducer binding and attenuate the subsequent transcriptional activation of virulence genes.

Similarly, the RhlR protein responds to C4-HSL and controls quorum sensing behaviors at later stages [8]. In the present study, molecular docking against the RhlR receptor (PDB ID: 8DQ0) revealed that, despite its smaller size, ascorbic acid (−5.6 kcal/mol) maintained contacts with the amino acid residues Tyr64, Tyr72, Asp81, Leu136, and Ser135—a finding consistent with the structural interaction patterns described by Martínez et al. (2026) and Khan et al. (2024) (13,34).

Finally, the third well-known quorum sensing (QS) system in *P. aeruginosa* is the Pqs system, which relies on alkyl-4-quinolone (AQ) signaling molecules. The biosynthesis of AQs requires a distinct set of enzymes: PqsA, PqsBC, PqsD, PqsE, and PqsH. PqsR (MvfR) functions as a critical transcriptional regulator within this pathway, playing an essential role in controlling Pqs-dependent virulence factor expression (35,36), hence, the PqsR protein (PDB ID: 4JVI) was selected as a target. Ascorbic acid also formed critical interactions within the PqsR active site, engaging residues Gln194, Ser196, and Ile236.

Taken together, these computational findings support the potential effect of ascorbic acid in inhibiting quorum sensing, given that it targets the canonical binding site of these three proteins.

The use of invertebrate larvae represents a robust and widely validated *in vivo* model for studying the infection dynamics of *P. aeruginosa*. Numerous reports confirm that inoculating *Galleria mellonella* with clinical isolates and other strains triggers acute lethality with a mortality rate approaching 100% within the first 48 hours post-infection driven by the *in vivo* secretion of key virulence factors (37). In our study, the assessment of infection using *T. molitor* showed a consistent pattern in the untreated control group, with lethality occurring within a similar timeframe; meanwhile, subinhibitory treatment with ascorbic acid significantly attenuated this mortality rate. Furthermore, it was observed that at a maximum concentration of 1000 µg/mL, the model organisms did not die, which demonstrates the biological safety of the treatment.

In pharmacology, as well as in drug repurposing and development, the percentage of hemolysis is a quantitative measure used to assess the extent to which red blood cells are ruptured by a chemical compound, drug, excipient, or delivery vehicle (such as solvents or nanoparticles)(38). The values obtained in our study remain below 5% a level considered safe and within the maximum permissible threshold according to various international standards(39,40). In the context of drug repurposing, the MTT assay is used to ensure cell viability of over 70% in healthy cell lines(41); our results, which show viability exceeding 90%, confirm the safety of ascorbic acid within established cytotoxicity parameters(42).

All of the above reflects the safety of ascorbic acid in the *Tenebrio molitor* model, as well as its low levels of hemolysis and cytotoxicity.

Furthermore, both *in vitro* and *in silico* tests indicate a potential inhibition of quorum sensing evidenced by the suppression of quorum sensing-dependent virulence factors at sub-inhibitory concentrations which confirms that the mechanism is indeed inhibition, rather than a reduction in bacterial cell density.

While this investigation utilizes a standardized experimental workflow previously applied by our group to characterize azelaic acid (19), comparing the two organic acids highlights fundamental physicochemical, mechanistic, and translational distinctions. In our prior study, azelaic acid a saturated C9 dicarboxylic acid with moderate lipophilicity attenuated *P. aeruginosa* virulence primarily through hydrophobic and polar contacts within the autoinducer-binding pockets. In contrast, ascorbic acid is a strongly hydrophilic, redox-active lactone (LogP = -1.50, TPSA = 104.06 Å^2^) that engages conserved polar residues in LasR (Thr75, Ser129), PqsR (Gln194, Ser196, Ile236), and RhlR (Trp68, Tyr72, Asp81, Ser135) via dense hydrogen-bonding networks despite its compact molecular scaffold. Crucially, unlike previous reports on sodium ascorbate that focused exclusively on in vitro phenotypes in reference strains (24), our findings demonstrate that free ascorbic acid maintains potent anti-virulence efficacy suppressing pyocyanin by >96% and elastase by up to 95.5% even against clinical PDR isolates (PaBro and PaHem) resistant to all conventional antipseudomonal classes, including colistin and ceftazidime–avibactam. Moreover, this study extends the evidence beyond in vitro assays by establishing for the first time that ascorbic acid confers up to 70% survival protection in *T. molitor* larvae challenged with hypervirulent (Pa14) or PDR (PaBro) strains, directly correlating with a >92% reduction in in vivo tissue pyocyanin levels. From a clinical standpoint, whereas azelaic acid is largely confined to topical use, the established systemic pharmacokinetics and high intravenous tolerability of ascorbic acid position it as a uniquely versatile candidate for repurposing as a systemic or inhaled adjuvant against *recalcitrant P. aeruginosa* infections.

## Conclusion

This study demonstrates that ascorbic acid (vitamin C) is a potentially effective, safe, and biocompatible anti-virulence agent capable of attenuating the pathogenicity of *Pseudomonas aeruginosa.* This includes reference strains such as Pa01 and the hypervirulent strain Pa14, as well as clinical isolates exhibiting multidrug resistance (MDR) and pandrug resistance (PDR). At subinhibitory concentrations 250–750 µg/mL, the compound reduces the production of critical virulence factors in a dose-dependent manner—decreasing pyocyanin by up to 99.72%, elastase by 95.52%, and alginate by 81.73%—by directly interfering with the transcriptional receptors of the quorum-sensing system (LasR, PqsR, and RhlR) through key interactions identified *in silico*.

Furthermore, safety evaluations confirmed high cellular compatibility, with viability in mouse mononuclear cells remaining above 94.95%, hemolysis levels below 3.99%, and a favorable pharmacokinetic and ADMET profile, with no evidence of genomic or hepatic toxicity. This attenuation of virulence translated into functional *in vivo* protection in a *Tenebrio molitor* model, where ascorbic acid reduced the production of bacterial pigments in the tissues and increased host survival by up to 70%. Taken together, these findings position ascorbic acid as a promising adjunctive alternative for combating recalcitrant infections, without exerting the selective pressure associated with conventional bactericidal antibiotics.

## Financing

The overall project did not receive dedicated funding. Part of the work conducted in collaboration with (A.P.P.R) was supported by the Coordenação de aperfeiçoamento de pessoal de nivel superior Brasil (CAPES)-Finance code 001.

## Acknowledgments

To the administration and laboratories of the QFB degree program for the support provided in carrying out this work.

## Code of ethics

All procedures involving experimental animals were conducted under the protocol approved by the Comité Interno para el Cuidado y Uso de los Animales de Laboratorio (CICUAL), Universidad Autónoma de Yucatán. The protocol was approved on 22 June 2026 under CEI-04-2026 and CICUAL 01-2026, for the project entitled “Estrategias bioquímicas y farmacéuticas dirigidas al análisis de la patogénesis molecular y tratamiento de enfermedades transmisibles y no transmisibles de importancia clínica.”

## References

1 Ho CS, Wong CTH, Aung TT, Lakshminarayanan R, Mehta JS, Rauz S, et al. Antimicrobial resistance: a concise update. Lancet Microbe. 2025 Jan;6(1):100947. doi: 10.1016/j.lanmic.2024.07.010.

2 Ahmed SK, Ramesh V, Abdulqadir SO, Hassan MG, Mohamud SM, Shaker SB, et al. Antimicrobial resistance: Impacts, challenges, and future prospects. J Med Surg Public Health. 2024;2:100081. doi: 10.1016/j.glmedi.2024.100081.

3 Michael CA, Gillings MR, Blaskovich MAT, Franks AE. The antimicrobial resistance crisis: An inadvertent, unfortunate but nevertheless informative experiment in evolutionary biology. Front Ecol Evol. 2021;9:692674. doi: 10.3389/fevo.2021.692674.

4 Miller WR, Arias CA. ESKAPE pathogens: antimicrobial resistance, epidemiology, clinical impact and therapeutics. Nat Rev Microbiol. 2024;22(10):598–616. doi: 10.1038/s41579-024-01054-w.

5 Qin S, Xiao W, Zhou C, Pu Q, Deng X, Lan L, et al. Pseudomonas aeruginosa: pathogenesis, virulence factors, antibiotic resistance, interaction with host, technology advances and emerging therapeutics. Signal Transduct Target Ther. 2022;7(1):199. doi: 10.1038/s41392-022-01056-1.

6 Letizia M, Diggle SP, Whiteley M. Pseudomonas aeruginosa: ecology, evolution, pathogenesis and antimicrobial susceptibility. Nat Rev Microbiol. 2025;23(11):701–717. doi: 10.1038/s41579-025-01193-8.

7 Miranda SW, Asfahl KL, Dandekar AA, Greenberg EP. Pseudomonas aeruginosa Quorum Sensing. Adv Exp Med Biol. 2022;1386:95–115. doi: 10.1007/978-3-031-08491-1_4.

8 Lin J, Cheng J. Quorum sensing in Pseudomonas aeruginosa and its relationship to biofilm development. In: Introduction to Biofilm Engineering. Washington, DC: American Chemical Society; 2019. p. 1–16. (ACS Symposium Series; vol. 1323). doi: 10.1021/bk-2019-1323.ch001.

9 Zheng M, Chen J, Qin G, et al. A Pseudomonas aeruginosa quorum-sensing inducer controls lung permeability in establishing chronic infection via EGFR. Nat Commun. 2026;17:276. doi: 10.1038/s41467-025-66989-x.

10 Schlichter Kadosh Y, Muthuraman S, Nisaa K, Ben-Zvi A, Karsagi Byron DL, Shagan M, et al. Pseudomonas aeruginosa quorum sensing and biofilm attenuation by a di-hydroxy derivative of piperlongumine (PL-18). Biofilm. 2024 Dec;8:100215. doi: 10.1016/j.bioflm.2024.100215.

11 Raya J, Montagut EJ, Marco MP. Analysing the integrated quorum sensing (IQS) system and its potential role in Pseudomonas aeruginosa pathogenesis. Front Cell Infect Microbiol. 2025;15:1575421. doi: 10.3389/fcimb.2025.1575421.

12 Sagar PK, Sharma P, Singh R. Inhibition of quorum sensing regulated virulence factors and biofilm formation by Eucalyptus globulus against multidrug-resistant Pseudomonas aeruginosa. J Pharmacopunct. 2022 Mar 31;25(1):37–45. doi: 10.3831/KPI.2022.25.1.37.

13 Martínez-González G, et al. Molecular insight into the inhibition of Pseudomonas aeruginosa quorum sensing by 5-bromoindole-3-carboxaldehyde and curcumin: A combined in vitro study, molecular dynamics, and docking studies. ACS Omega. 2026. doi: 10.1021/acsomega.6c02161.

14 Verghese RJ, Mathew SK, David A. The antimicrobial activity of vitamin C has been demonstrated against uropathogenic Escherichia coli and Klebsiella pneumoniae. J Curr Res Sci Med. 2017;3(2):88–93. doi: 10.4103/jcrsm.jcrsm_35_17.

15 Clinical and Laboratory Standards Institute (CLSI). Methods for dilution antimicrobial susceptibility tests for bacteria that grow aerobically; Approved standard—Eighth edition. CLSI document M07-A8. Wayne, PA: Clinical and Laboratory Standards Institute; 2009. Vol. 26, No. 2.

16 Adamczak A, Ożarowski M, Karpiński TM. Curcumin, a natural antimicrobial agent with strain-specific activity. Pharmaceuticals. 2020;13(7):153. doi: 10.3390/ph13070153.

17 Lugo-Gutiérrez DA, Martínez-González G, Santos-López CS, Almeida-Villegas JA. First report: Tagetes erecta inhibits quorum-sensing in Pseudomonas aeruginosa. Ars Pharm. 2026;67(2):188–199. doi: 10.30827/ars.v67i2.35452.

18 Ohman DE, Cryz SJ, Iglewski BH. Isolation and characterization of Pseudomonas aeruginosa PAO1 mutant that produces altered elastase. J Bacteriol. 1980;142(3):836–842. doi: 10.1128/jb.142.3.836-842.1980.

19 Espinosa Arriaga M, Palacios Rodríguez AP, García Contreras R, et al. Azelaic acid as a novel antivirulence agent against Pseudomonas aeruginosa: In silico, in vitro and in vivo efficacy and biocompatibility. bioRxiv. 2026. doi: 10.64898/2026.03.18.712801.

20 a) Amin K, Dannenfelser RM. In vitro hemolysis: Guidance for the pharmaceutical scientist. J Pharm Sci. 2006 Jun;95(6):1173–1176. doi: 10.1002/jps.20627. b) Esnaashari F, Zamani H, Zahmatkesh H, et al. Berberine decorated zinc oxide loaded chitosan nanoparticles a potent anti cancer agent against breast cancer. Sci Rep. 2025;15:3185. doi: 10.1038/s41598-025-87445-2.

21 De Sena Pereira VS, Silva de Oliveira CB, Fumagalli F, da Silva Emery F, da Silva NB, de Andrade-Neto VF. Cytotoxicity, hemolysis and in vivo acute toxicity of 2-hydroxy-3-anilino-1,4-naphthoquinone derivatives. Toxicol Rep. 2016;3:756–762. doi: 10.1016/j.toxrep.2016.09.007.

22 Schake P, Bolz SN, Linnemann K, Schroeder M. PLIP 2025: introducing protein-protein interactions to the protein-ligand interaction profiler. Nucleic Acids Res. 2025;53(W1):W463–W465. doi: 10.1093/nar/gkaf361.

23 Chadha J, Harjai K, Chhibber S. Repurposing phytochemicals as anti-virulent agents to attenuate quorum sensing-regulated virulence factors and biofilm formation in Pseudomonas aeruginosa. Microb Biotechnol. 2022 Jun;15(6):1695–1718. doi: 10.1111/1751-7915.13981.

24 El-Mowafy SA, Shaaban MI, Abd El Galil KH. Sodium ascorbate as a quorum sensing inhibitor of Pseudomonas aeruginosa. J Appl Microbiol. 2014 Nov;117(5):1388–1399. doi: 10.1111/jam.12631.

25 Das T, Das B, Young BC, Aldilla V, Sabir S, Almohaywi B, et al. Ascorbic acid modulates the structure of the Pseudomonas aeruginosa virulence factor pyocyanin and ascorbic acid-furanone-30 combination facilitate biofilm disruption. Front Microbiol. 2023 Jul 13;14:1166607. doi: 10.3389/fmicb.2023.1166607.

26 Mosallam FM, Abbas HA, Shaker GH, Gomaa SE. Alleviating the virulence of Pseudomonas aeruginosa and Staphylococcus aureus by ascorbic acid nanoemulsion. Res Microbiol. 2023 Sep-Oct;174(7):104084. doi: 10.1016/j.resmic.2023.104084.

27 Li Q, Mao S, Wang H, Ye X. The molecular architecture of Pseudomonas aeruginosa quorum-sensing inhibitors. Mar Drugs. 2022 Aug 16;20(8):488. doi: 10.3390/md20080488.

28 Zhou JF, Liang ZW, Yin KY, et al. Quorum sensing inhibitor: an effective strategy to attenuate the virulence and drug resistance of Pseudomonas aeruginosa. Food Med Homol. 2025;2(4):9420066. doi: 10.26599/FMH.2025.9420066.

29 Rutherford ST, Bassler BL. Bacterial quorum sensing: its role in virulence and possibilities for its control. Cold Spring Harb Perspect Med. 2012 Nov 1;2(11):a012427. doi: 10.1101/cshperspect.a012427.

30 Gambello MJ, Kaye S, Iglewski BH. LasR of Pseudomonas aeruginosa is a transcriptional activator of the alkaline protease gene (apr) and an enhancer of exotoxin A expression. Infect Immun. 1993 Apr;61(4):1180–1184. doi: 10.1128/iai.61.4.1180-1184.1993.

31 Tuon FF, Dantas LR, Suss PH, Tasca Ribeiro VS. Pathogenesis of the Pseudomonas aeruginosa biofilm: A review. Pathogens. 2022;11(3):300. doi: 10.3390/pathogens11030300.

32 Shravani V, Girija A, Krishnan M, Babu S. Anti-quorum sensing activity of Boerhavia diffusa against Pseudomonas aeruginosa PAO1. Bioinformation. 2023;19(3):310–314. doi: 10.6026/97320630019310.

33 Bottomley MJ, Muraglia E, Bazzo R, Carfì A. Molecular insights into quorum sensing in the human pathogen Pseudomonas aeruginosa from the structure of the virulence regulator LasR bound to its autoinducer. J Biol Chem. 2007 May 4;282(18):13592–13600. doi: 10.1074/jbc.M700556200.

34 Khan MA, Shahid M, Celik I, Khan HM, Shahzad A, Husain FM, et al. Attenuation of quorum sensing regulated virulence functions and biofilm of pathogenic bacteria by medicinal plant Artemisia annua and its phytoconstituent 1,8-cineole. Microsc Res Tech. 2024 Jan;87(1):133–148. doi: 10.1002/jemt.24418.

35 Lee J, Zhang L. The hierarchy quorum sensing network in Pseudomonas aeruginosa. Protein Cell. 2015 Jan;6(1):26–41. doi: 10.1007/s13238-014-0100-x.

36 Jayaraman M, Gosu V, Kumar R, Jeyaraman J, Lee HK, Shin D. Exploring marine natural products as potential quorum sensing inhibitors by targeting the PqsR in Pseudomonas aeruginosa: Virtual screening assisted structural dynamics study. PLoS One. 2025;20(2):e0319352. doi: 10.1371/journal.pone.0319352.

37 Andrejko M, Zdybicka-Barabas A, Cytryńska M. Diverse effects of Galleria mellonella infection with entomopathogenic and clinical strains of Pseudomonas aeruginosa. J Invertebr Pathol. 2014 Jan;115:14–25. doi: 10.1016/j.jip.2013.10.006.

38 Mohapatra S, Ranjan S, Dasgupta N, Thomas S, Mishra RK, editors. Applications of targeted nano drugs and delivery systems. Amsterdam: Elsevier; 2018. Chapter 18, Transdermal and intravenous nano drug delivery systems: Present and future; p. 483–510. doi: 10.1016/B978-0-12-814029-1.00018-1.

39 Baraka K, Abozahra R, Khalaf E, Bennaya ME, Abdelhamid SM. Repurposing of paroxetine and fluoxetine for their antibacterial effects against clinical Pseudomonas aeruginosa isolates in Egypt. AIMS Microbiol. 2025 Feb 5;11(1):126–149. doi: 10.3934/microbiol.2025007.

40 Sæbø IP, Bjørås M, Franzyk H, Helgesen E, Booth JA. Optimization of the hemolysis assay for the assessment of cytotoxicity. Int J Mol Sci. 2023 Jan 29;24(3):2914. doi: 10.3390/ijms24032914.

41 Nica DF, Cosoroabă RM, Dinu □, Dumitrel □I, Chioran D, Tănase A, et al. Exploring thymol’s cytocompatibility and potential selective cytotoxicity in human primary gingival fibroblasts and pharyngeal carcinoma cells: An in vitro and in ovo investigation. Dent J (Basel). 2026 Feb 12;14(2):105. doi: 10.3390/dj14020105.

42 Lacina L, Kejík Z, Pacák T, Vašáková MK, Hoznauerová L, Škopek J, et al. Novel soluble bazedoxifene formulation gains antiproliferative and migrastatic effect in squamous cell carcinoma cells. Sci Rep. 2026 Mar 17;16(1):13743. doi: 10.1038/s41598-026-43364-4.

43 Magiorakos AP, Srinivasan A, Carey RB, Carmeli Y, Falagas ME, Giske CG,, et al. Multidrug-resistant, extensively drug-resistant and pandrug-resistant bacteria: an international expert proposal for interim standard definitions for acquired resistance. Clin Microbiol Infect. 2012 Mar;18(3):268–81. doi: 10.1111/j.1469-0691.2011.03570.x.

44 Clinical and Laboratory Standards Institute. Performance Standards for Antimicrobial Susceptibility Testing. 36th ed. CLSI supplement M100. Wayne, PA: Clinical and Laboratory Standards Institute; 2026.

